# Clinical and Functional Significance of N-acetyltransferase 9 in Hepatocellular Carcinoma

**DOI:** 10.64898/2026.12.14.774082

**Authors:** Chao Sun, Fan Jiang, Chenglong Gao, Tong Cheng, Wentao Zhu, Yijun Wan, Dali Wang, Haishen Yang, Wei Hu, Zengtao Bao

## Abstract

**Background:** Globally, liver cancer, particularly hepatocellular carcinoma (HCC), continues to account for a substantial proportion of cancer-associated deaths. Although protein acetylation and N-acetyltransferase family enzymes have been increasingly linked to malignant tumor behavior, the prognostic value and functional role of N-acetyltransferase 9 (NAT9) in HCC have not yet been fully defined.

**Methods:** NAT9 expression was evaluated using TCGA-LIHC and GEO datasets and further examined in clinical HCC specimens by Western blotting and immunohistochemistry and in cultured liver cancer cells by RT-qPCR and Western blotting. Overall survival was assessed using Kaplan–Meier and Cox regression analyses. Loss- and gain-of-function assays and a xenograft model were used to investigate the biological effects of NAT9. Pathway enrichment, GSEA, TIMER-based immune-infiltration analysis and Western blotting were used to explore NAT9-associated signaling features.

**Results:** NAT9 was upregulated in HCC tissues and liver cancer cell lines. Higher NAT9 expression was associated with poorer overall survival in both the TCGA-LIHC and institutional cohorts, although the institutional multivariable estimate was imprecise because of the limited sample size. NAT9 knockdown suppressed HCC cell proliferation, migration and invasion, whereas NAT9 overexpression enhanced cell migration. Xenografts derived from shNAT9-Hep3B cells showed slower growth than control xenografts. NAT9-associated genes were enriched in mTOR, PI3K-AKT-mTOR and focal adhesion pathways, and NAT9 knockdown was accompanied by reduced phosphorylation of mTOR and p70S6K. Higher NAT9 expression was also associated with lower TIMER-estimated infiltration of several immune-cell populations and with complement/coagulation-related pathway signatures.

**Conclusions:** NAT9 is upregulated in HCC and is associated with unfavorable clinical outcomes. Functional perturbation supports a role for NAT9 in malignant HCC cell phenotypes, whereas the mTOR- and immune-related findings remain associative and require further mechanistic validation.

## Introduction

As the predominant histological form among primary hepatic malignancies, hepatocellular carcinoma (HCC) continues to impose a substantial disease burden worldwide^1–3^. GLOBOCAN-derived data indicated that liver cancer accounted for an estimated 866,136 incident cases and 758,725 deaths globally in 2022, underscoring its considerable lethality relative to incidence and its uneven distribution across different regions^1,2^. Despite advances in surveillance, surgery, locoregional therapy, molecularly guided treatment and immune checkpoint-based therapy, HCC is still frequently diagnosed only after progression to intermediate or advanced stages, resulting in persistently poor long-term survival^3–5^. Therefore, identifying molecular drivers and reliable prognostic biomarkers is important for improving risk stratification and developing novel therapeutic strategies for HCC^3,5,6^.

Acetylation of proteins represents a common form of post-translational regulation and plays important roles in controlling protein stability, subcellular distribution, molecular interactions, chromatin remodeling and signal transduction^7,8^. Acetyltransferases catalyze the transfer of acetyl groups from acetyl-CoA to defined substrates, such as protein N-termini and lysine residues, thereby participating in the regulation of cell-cycle progression, cytoskeletal organization, metabolic activity and tumor development^9–11^. Pan-cancer analyses suggest that altered expression of N-terminal acetyltransferase genes is a recurrent feature across malignancies and may be linked with patient survival ^12^. In HCC, NatB-mediated N-terminal acetylation has been reported to support proliferation and tumor formation, and other acetyltransferases such as NAT10 have been associated with clinical outcome ^13,14^. These observations support the relevance of acetyltransferase-dependent regulation in liver cancer biology^10–15^.

NAT9 is annotated as a protein-coding gene with predicted N-acetyltransferase-related activity, and NCBI Gene suggests that NAT9 may enable tubulin N-terminal methionine acetyltransferase activity and participate in protein-containing complexes^16^. Because microtubules and tubulin post-translational modifications regulate cell division, cell shape, intracellular transport and motility, this annotation raises the possibility that NAT9 may be linked to cellular processes involving cytoskeletal organization and cell motility^13–18^. However, unlike extensively investigated acetyltransferases such as NAT10 and components of the NatB complex, NAT9 has received limited attention in malignancies, and its contribution to HCC pathobiology remains largely undefined^13–17^. Given the importance of cytoskeletal regulation, protein acetylation and cell motility in tumor progression, the limited knowledge of NAT9 in cancer provides a rationale for investigating its expression, biological relevance and associated signaling features in HCC^8,9,18^.

Because the downstream signaling context of NAT9 in HCC remains unknown, we considered major HCC-associated pathways that regulate tumor growth, survival and motility as potential candidates for exploratory pathway analysis. The PI3K-AKT-mTOR axis serves as an important regulatory hub for cell growth, protein synthesis, metabolic reprogramming, viability, invasiveness, autophagy and resistance to therapy^19–21^. Dysregulation of this pathway is common in HCC and is considered a key driver of tumor initiation, progression, metabolic reprogramming and treatment resistance ^19–21^. In parallel, focal adhesion signaling and cytoskeletal remodeling facilitate tumor cell migration and invasion by coordinating interactions between cancer cells and the extracellular matrix ^22^. These processes are closely connected with tumor metastasis, matrix remodeling and poor prognosis, providing a broader biological context for evaluating signaling pathways associated with NAT9-related tumor-cell phenotypes ^18–20,22,23^.

In addition to tumor-intrinsic signaling, the tumor immune microenvironment influences HCC progression and treatment response ^18,24,25^. Different immune-cell compartments, including CD8+ cytotoxic lymphocytes, NK cells, dendritic-cell populations, macrophages and neutrophils, participate in antitumor surveillance and may influence tumor progression, immune evasion and sensitivity to immunotherapy^24–26^. Complement- and coagulation-related inflammatory pathways may also participate in HCC immune remodeling, although their effects may vary depending on tumor context and immune status ^27^. Integrating transcriptomic data with immune-infiltration estimation may therefore provide additional insight into the clinical implications of candidate oncogenic genes ^28^.

Here, we assessed NAT9 expression and its prognostic value by integrating public HCC cohorts with local clinical specimens, performed in vitro loss- and gain-of-function assays and an in vivo xenograft assay to evaluate its biological function, and explored NAT9-related signaling pathways and immune microenvironment associations. Overall, our data identify NAT9 as an upregulated molecule in HCC with potential prognostic relevance, and suggest associations between NAT9 expression, aggressive tumor-cell behavior, mTOR-related signaling and immune-infiltration features. Importantly, the predicted tubulin-related annotation of NAT9 was considered as background functional information rather than an established mechanism, whereas mTOR-related signaling emerged from the pathway analyses performed in the present study.

## Materials and Methods

### Acquisition and Processing of Publicly Available Datasets

For HCC cases, RNA-seq transcriptomic data together with matched clinicopathological information were sourced from TCGA-LIHC (https://portal.gdc.cancer.gov)^29^. The GEO microarray datasets GSE46408 and GSE57957, together with the murine HCC model dataset GSE2127, were obtained from the GEO database (https://www.ncbi.nlm.nih.gov/geo/)^30^. GSE2127 is a Mus musculus dataset derived from a Txnip-deficient HCC model and was analyzed separately as supportive cross-species evidence; it was not pooled with or directly compared quantitatively with the human cohorts. TCGA-LIHC was used to assess NAT9 expression and survival outcomes, whereas GSE46408 and GSE57957 provided external validation in human tissues and GSE2127 provided supportive cross-species evidence. TCGA and GEO data were downloaded and processed according to standard analytical workflows. For GEO-derived datasets, probe identifiers were converted into official gene symbols according to the corresponding platform annotation files. If more than one probe matched a single gene, the mean expression level was used for downstream analysis. Data preprocessing and figure generation were completed in R software.

### Clinical tissue specimens

This study included 57 surgically resected HCC cases treated between July 2020 and June 2025 at Lianyungang Clinical College, Nanjing Medical University. For every case, archived tumor blocks and corresponding adjacent non-tumorous hepatic samples were available, with the diagnosis of HCC confirmed through histopathological evaluation. Demographic data, clinicopathological parameters, TNM classification and follow-up records were retrospectively extracted from the medical record system.

Clinical staging was based on the eighth edition of the AJCC/UICC TNM classification. Patients who underwent preoperative radiotherapy, chemotherapy, molecularly targeted therapy, immunotherapy or other anti-cancer interventions were excluded. Among the enrolled cases, a subset of 45 cases with complete follow-up records was used for overall survival assessment and Cox proportional hazards modeling. A total of 29 deaths were recorded among these 45 patients during follow-up.

Between May 2025 and December 2025, fresh matched malignant and adjacent non-tumorous hepatic specimens from three HCC cases were collected to provide additional experimental assessment of NAT9 expression at the protein level. After surgical removal, the specimens were promptly snap-frozen in liquid nitrogen and kept at −80°C until further analysis. This study was approved by the Ethics Committee of the First People’s Hospital of Lianyungang City (approval no. KY-20251118001-01). Written informed consent was obtained from all patients included in the institutional cohort for the use of clinical data and tissue specimens in this study.

### Survival analysis

For TCGA-LIHC cases, the median NAT9 expression value was used as the cutoff to define NAT9-high and NAT9-low patient categories. The median was selected because NAT9 expression in TCGA-LIHC is a continuous transcriptomic variable, and median dichotomization provides an objective cohort-based threshold without relying on immunohistochemical scoring criteria. OS was selected to represent survival outcome. For the institutional cohort, OS was calculated from the date of surgery to death from any cause or the date of the last follow-up for patients who remained alive. Patients who were alive at the last follow-up were treated as censored observations. The median follow-up duration was estimated using the reverse Kaplan–Meier method. The prognostic biomarker component of this study was reported with reference to the Reporting Recommendations for Tumor Marker Prognostic Studies (REMARK) guidelines^33,34^.

Survival outcomes were analyzed with Kaplan–Meier curves and compared using the log-rank test. The associations of NAT9 expression and clinicopathological characteristics with OS were first examined through univariate Cox analysis. Variables with a P value < 0.05 in the univariate Cox analysis were subsequently entered into the multivariable Cox model. In the institutional cohort, these variables included T stage, N stage, M stage and NAT9 expression. Given the relatively small size of the institutional cohort and the limited number of survival events, the multivariable analysis in this cohort was considered exploratory, and the resulting effect estimates were interpreted cautiously.

Within the local patient cohort, NAT9 protein expression was evaluated based on immunohistochemical scoring. Patients with IHC scores ranging from 0 to 4 were categorized into the NAT9-low group, while those with scores from 5 to 12 were defined as the NAT9-high group. This cutoff was based on the semiquantitative IHC scoring system used for the local tissue cohort and was therefore distinct from the transcriptome-based median cutoff applied to TCGA-LIHC. Survival analyses were carried out in 45 patients with complete follow-up information.

### Evaluation of Tumor Immune Infiltration

The association between NAT9 levels and immune microenvironmental features in HCC was assessed using TIMER. This analysis focused on representative immune components, including B-cell, CD8+ T-cell, CD4+ T-cell, macrophage, neutrophil and dendritic-cell populations, based on their estimated infiltration levels. Correlation coefficients and corresponding statistical significance values were obtained directly from the TIMER results. These analyses were exploratory and were used to evaluate correlations between NAT9 expression and computationally estimated immune-cell infiltration rather than to infer functional effects on the tumor immune microenvironment.

### Cell culture, lentiviral transduction and plasmid transfection

Human hepatoma cell lines, including Hep3B, PLC/PRF/5, HepG2 and Huh7, were obtained from ATCC. Cell culture was performed in DMEM supplemented with 10% FBS (Gibco, USA) and 1% penicillin-streptomycin, and cultures were kept at 37°C in a humidified incubator containing 5% CO₂. Mycoplasma contamination was monitored routinely throughout the experimental process.

Primary patient-derived hepatocytes (PPHs) were isolated from non-tumorous hepatic tissues adjacent to the tumor in patients receiving radical resection for HCC. Adjacent liver samples were obtained at a distance of at least 2 cm from the tumor edge and were confirmed by pathological examination to be free of tumor cell infiltration. Immediately after resection, fresh tissues were transferred in sterile pre-chilled PBS, and primary hepatocytes were isolated by collagenase digestion. The isolated PPHs were cultured in hepatocyte-specific medium under standard humidified incubation conditions of 37°C and 5% CO₂.

For NAT9 silencing, Hep3B and Huh7 cells were chosen because preliminary expression screening showed relatively high endogenous NAT9 levels in these two cell lines. Lentiviral vectors carrying NAT9-targeting short hairpin RNAs were introduced into Hep3B and Huh7 cells according to the supplier’s instructions. Following transduction with polybrene supplementation, stable NAT9-knockdown cells were established by puromycin selection for approximately 7–10 days. The targeting sequences were: shNAT9#1, 5′-CGCTAGGTCTGACCAAGTTTG-3′; shNAT9#2, 5′-

GATGTTCCAGAAACTTCACTT-3′. Cells carrying a non-targeting shRNA served as the shNC control. NAT9 silencing was verified at both mRNA and protein levels by RT-qPCR and Western blotting, and the shRNA construct with stronger knockdown efficiency was selected for subsequent functional assays and xenograft experiments.

For gain-of-function experiments, PLC/PRF/5 cells were used because they exhibited relatively low basal NAT9 expression. The full-length coding sequence of human NAT9 was cloned into pcDNA3.1 to generate the NAT9 overexpression plasmid (oeNAT9). Empty pcDNA3.1-transfected cells served as the oeNC control. PLC/PRF/5 cells were transfected with oeNAT9 or oeNC using Lipofectamine 3000, and cell samples were collected 48 h later for RT-qPCR, Western blotting and wound-healing assays.

### Reverse transcription-quantitative PCR (RT-qPCR)

Total RNA was extracted from cultured cell samples using TRIzol reagent according to the manufacturer’s instructions. RNA concentration and purity were assessed spectrophotometrically, and first-strand cDNA was synthesized using PrimeScript RT Master Mix. RT-qPCR was performed using SYBR Green chemistry on a real-time PCR system. β-actin was used as the internal reference, and relative NAT9 expression was calculated using the 2^−ΔΔCt method. Each sample was analyzed in three technical replicates, and melt-curve analysis was performed to confirm amplification specificity. The primer sequences were as follows: NAT9 forward, 5′-AGGAAGATGCAGACAAGTGT-3′; NAT9 reverse, 5′-TGCAATCATGACCTCGATCT-3′; β-actin forward, 5′-GATTCCTATGTGGGCGACGA-3′; and β-actin reverse, 5′-CACAGGACTCCATGCCCAG-3′.

### Western blotting

For immunoblot analysis, cultured cell pellets and tissue specimens were processed in RIPA lysis buffer supplemented with protease and phosphatase inhibitor cocktails to generate total protein extracts. Protein concentrations were determined by the BCA method. After adjustment to equal loading quantities, proteins were separated by SDS-PAGE and transferred onto PVDF membranes. The membranes were blocked for 1 h at room temperature in 5% non-fat milk or 5% BSA, followed by overnight incubation at 4°C with the indicated primary antibodies.

The antibodies used in this study included NAT9 (PAB42191, Bioswamp), mTOR (66888-1-Ig, Proteintech), phosphorylated mTOR at Ser2448 (67778-1-Ig, Proteintech), β-actin (20536-1-AP, Proteintech), p70S6K (14485-1-AP, Proteintech) and phosphorylated p70S6K at Thr389 (28735-1-AP, Proteintech). For NAT9 immunoblotting, antibody specificity was additionally assessed by genetic knockdown, as the NAT9 immunoreactive band was markedly reduced following shNAT9 transduction. After primary antibody incubation, the membranes were washed and exposed to HRP-labeled secondary antibodies. Immunoreactive bands were visualized using enhanced chemiluminescence reagents.

Densitometric analysis was performed with Image Lab software. NAT9, total mTOR and total p70S6K were normalized against β-actin. The relative phosphorylation levels of mTOR and p70S6K were calculated by normalizing p-mTOR and p-p70S6K to total mTOR and total p70S6K, respectively.

### Immunohistochemistry and scoring

For immunohistochemical analysis, 4-μm FFPE sections were first heated at 70°C for 1 h. After removal of paraffin with xylene, the sections were passed through graded ethanol solutions for rehydration. Antigen retrieval was performed by heating the slides in citrate buffer. To quench endogenous peroxidase activity, the sections were treated with 0.3% hydrogen peroxide, followed by blocking with 10% normal goat serum. The slides were then incubated overnight at 4°C with rabbit anti-NAT9 antibody (HPA021820, Atlas Antibodies, Sweden). The HPA021820 antibody is distinct from the antibody used for Western blotting and was selected for tissue immunohistochemistry based on its established use in Human Protein Atlas tissue-profiling resources. After washing, an HRP-labeled secondary antibody was applied, and the staining signal was developed with DAB. Hematoxylin was used for nuclear counterstaining, after which the sections were dehydrated and mounted.

Two pathologists independently assessed NAT9 immunostaining without knowledge of the clinicopathological information. The percentage of positive cells was assigned a score of 1, 2, 3 or 4, corresponding to <25%, 25%–50%, 51%–75% and >75% positive staining, respectively. Staining intensity was recorded as 0, 1, 2 or 3, indicating absent, weak, moderate and strong staining. The overall IHC score was obtained by multiplying the positivity score by the intensity score. Samples with scores of 0–4 were considered to have low NAT9 expression, whereas scores of 5–12 were classified as high NAT9 expression.

### CCK-8 proliferation assay

Cell growth was measured with the Cell Counting Kit-8 assay. Stable Hep3B and Huh7 cells carrying shNC or shNAT9 were plated in 96-well plates at the predetermined cell density. At 0, 24, 48, 72 and 96 h after plating, CCK-8 reagent was added to the culture wells, and the plates were incubated for another 1–2 h at 37°C. Absorbance was then measured at 450 nm using a microplate reader. Each condition contained technical replicates, and the experiment was repeated independently at least three times.

### Wound-healing assay

Cell motility was examined using a scratch-wound assay. Hep3B and Huh7 cells with stable shNC or shNAT9 transduction, together with PLC/PRF/5 cells transfected with oeNC or oeNAT9, were grown in 6-well plates until the monolayer reached approximately 90% confluence. A straight scratch was made with a sterile 200 μL pipette tip. Floating and detached cells were removed by gentle PBS washing. The cultures were then maintained in serum-free or low-serum medium to reduce the contribution of cell proliferation to wound closure. Images from the same scratched regions were acquired at 0, 12 and 24 h. Wound closure was analyzed with ImageJ and expressed as the percentage reduction in wound area relative to the initial wound size. The experiment was repeated independently at least three times, with measurements from technical replicates within each experiment averaged before statistical analysis.

### Transwell invasion assay

The invasive ability of HCC cells was evaluated using Transwell chambers coated with Matrigel. Cells transduced with shNC or shNAT9 were suspended in serum-free DMEM and seeded into the upper chambers. DMEM containing 10% FBS was added to the lower chambers as the chemoattractant. After 24 h of incubation, cells remaining on the upper surface of the membrane were removed carefully with a cotton swab. Cells that had passed through the Matrigel-coated membrane were fixed, stained with crystal violet, photographed under a microscope and counted in randomly selected fields. The experiment was repeated independently at least three times, and counts from multiple microscopic fields within each experiment were treated as technical measurements rather than independent biological replicates.

### Subcutaneous xenograft assay

All animal experiments were approved by the Animal Ethical and Welfare Committee of KDC of NJMU (approval no. IACUC-26DS002) and were conducted in accordance with institutional guidelines for the care and use of laboratory animals and applicable veterinary guidelines, including the AVMA Guidelines for the Euthanasia of Animals. Male BALB/c nude mice aged 4–6 weeks and weighing 18–22 g were used for the xenograft experiments. The mice were housed under specific pathogen-free conditions with controlled temperature and humidity, a 12-h light/dark cycle, and free access to food and water. After 3 days of adaptation, the mice were randomly allocated to the shNC and shNAT9 groups, with three mice assigned to each group. Stable shNC-Hep3B and shNAT9-Hep3B cells were harvested during logarithmic growth, rinsed and resuspended in sterile PBS. Before injection, the cell suspension was combined with an equal volume of Matrigel. Each mouse received 1 × 10⁶ cells in a final volume of 200 μL by subcutaneous injection into the right axillary region. Tumor formation and general physical condition were checked regularly. Tumor length (a) and width (b) were recorded every 3 days with a caliper, and tumor volume was calculated as V = 0.5 × a × b². Humane endpoints included excessive tumor burden, tumor ulceration or necrosis, body-weight loss greater than 20%, impaired mobility, persistent distress, or inability to access food or water. At the end of the experiment, mice were euthanized by carbon dioxide inhalation using a gradually filled chamber. The animals were continuously observed until respiratory arrest, and death was further confirmed by cervical dislocation before tissue collection. Xenograft tumors were excised and photographed. Following collection, portions of the excised tumor tissues were fixed, while the remaining tissues were stored at −80°C.

### Statistical analysis

R, SPSS and GraphPad Prism were used for statistical processing and figure preparation. Unless otherwise stated, continuous variables are shown as the mean ± standard deviation. For two-group comparisons, either Student’s t-test or the Mann–Whitney U test was applied according to data distribution. When more than two groups were compared, one-way ANOVA or the Kruskal–Wallis test was selected as appropriate. Categorical variables were examined using the chi-square test or Fisher’s exact test. Survival curves were generated by the Kaplan–Meier method, and differences between curves were tested with the log-rank method. The median follow-up duration for the institutional cohort was estimated using the reverse Kaplan–Meier method. Cox proportional hazards regression was applied for prognostic assessment.

Spearman’s correlation analysis was used to evaluate relationships between gene expression and immune-cell infiltration. Statistical significance was defined as a two-sided P value < 0.05. For bioinformatics analyses involving multiple comparisons, Benjamini–Hochberg correction was used where appropriate.

## Results

### NAT9 is frequently elevated in clinical HCC samples and hepatoma cell lines

NAT9 levels were systematically examined across 33 tumor types using TCGA data. Relative to matched normal tissues, NAT9 showed increased expression in a variety of cancers. In particular, LIHC samples displayed a pronounced increase in NAT9, suggesting its possible relevance to hepatocellular carcinoma progression (Figure 1A).

**Figure 1.**
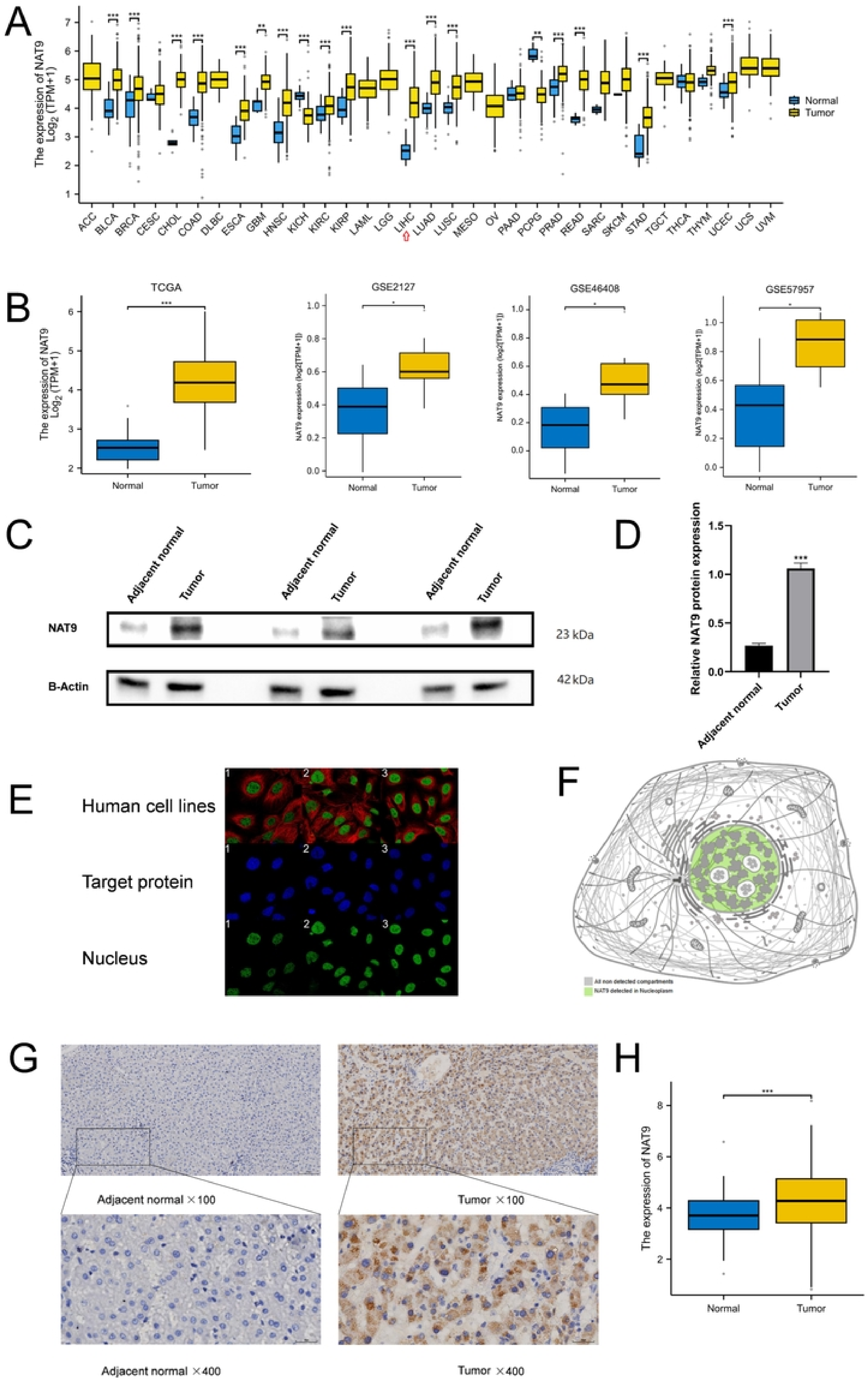
NAT9 is upregulated in HCC tissues and cell lines. (A) Pan-cancer analysis of NAT9 expression. (B) NAT9 expression in the TCGA-LIHC cohort and independent GEO datasets, including the human datasets and the GSE2127 mouse HCC model analyzed separately. (C) Representative Western blotting images of NAT9 in paired HCC and adjacent non-tumorous tissues from three patients (n=3 paired samples). (D) Quantification of NAT9 protein expression in the three paired fresh-tissue samples. (E, F) Immunofluorescence staining of NAT9 from The Human Protein Atlas. (G) Representative immunohistochemical staining images of NAT9 in HCC tissues and adjacent non-tumorous liver tissues ( ×100 and ×400). Data are presented as the mean ± standard deviation. *P < 0.05, **P < 0.01, ***P < 0.001. (H) Immunohistochemical analysis of NAT9 protein expression in HCC tissues and adjacent non-tumorous liver tissues.

To further characterize NAT9 dysregulation in hepatocellular carcinoma, we assessed its expression using TCGA-LIHC data together with two independent GEO microarray datasets, GSE46408 and GSE57957. Across these datasets, HCC tissues consistently exhibited higher NAT9 abundance than normal liver tissues or matched adjacent non-tumorous samples. A comparable upward trend was also observed in the HCC-associated mouse model dataset GSE2127, offering additional support from an experimental model of liver carcinogenesis. Overall, these results support recurrent NAT9 elevation in HCC and imply a possible role in hepatocarcinogenesis (Figure 1B).

To provide additional protein-level support for the above observations, matched malignant and adjacent non-tumorous hepatic specimens from three patients at the First People’s Hospital of Lianyungang City, China, were analyzed by immunoblotting. NAT9 protein abundance was markedly greater in tumor samples than in paired non-tumorous tissues (Figure 1C, D).

To further support the biological relevance of NAT9 in liver tissue, we examined NAT9 expression and localization using The Human Protein Atlas. Immunofluorescence data showed that NAT9 was mainly localized in the nucleoplasm, according to the Human Protein Atlas (Figure 1E, F).

Immunohistochemistry of 57 paired clinical HCC samples from the First People’s Hospital of Lianyungang City further substantiated the Western blotting findings. High NAT9 expression was detected in 77.2% (44/57) of HCC tissues, markedly higher than the 19.3% (11/57) observed in adjacent non-tumorous liver tissues. In addition, NAT9 immunohistochemical staining scores were substantially increased in HCC specimens relative to the matched adjacent tissues (7.92 ± 3.76 vs. 3.80 ± 2.88, P = 7.26 × 10⁻⁷), supporting elevated NAT9 protein expression in HCC (Figure 1G, H).

### High NAT9 levels are linked to poor survival outcomes in HCC

Survival curves from TCGA-LIHC revealed a clear separation between NAT9-high and NAT9-low patients, with the high-expression group showing markedly poorer overall survival (Figure 2A). In the TCGA Cox regression analysis, high NAT9 expression indicated increased mortality risk in the univariate model (HR = 1.916, 95% CI: 1.346-2.728, P < 0.001) and remained independently associated with poor OS after adjustment for significant clinicopathological variables (HR = 2.463, 95% CI: 1.550-3.916, P < 0.001) (Table I).

**Figure 2.**
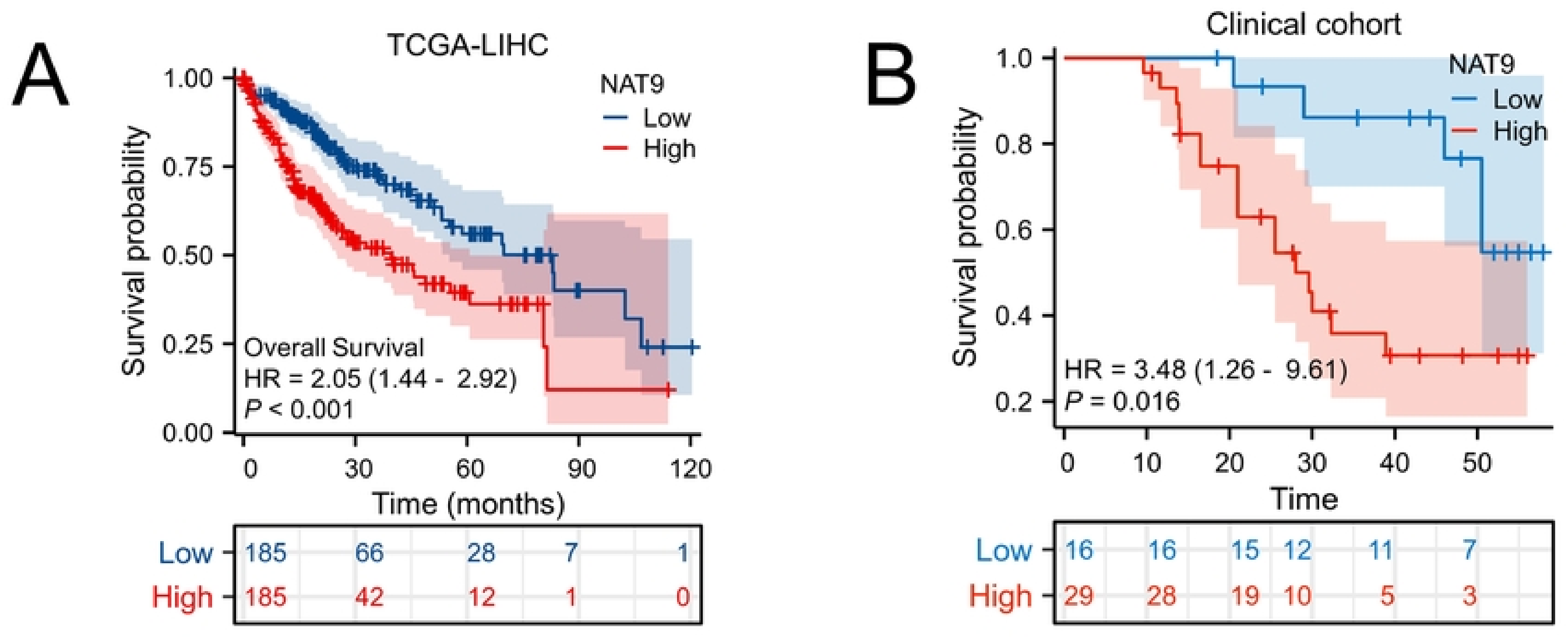
Prognostic significance of NAT9 in HCC. (A) Kaplan-Meier analysis of overall survival according to NAT9 expression in the TCGA-LIHC cohort. (B) Kaplan-Meier analysis of overall survival according to NAT9 expression in the local clinical cohort.

**Table I.** Univariate and multivariable Cox regression analyses of overall survival in TCGA-LIHC.

| **Variable** | **N** | **Univariate HR (95% CI)** | **P value** | **Multivariable HR (95% CI)** | **P value** |
|---|---|---|---|---|---|
| **Age >60 vs <=60** | 373 | 1.205 (0.850-1.708) | 0.295 | - | - |
| **Male vs female** | 373 | 0.793 (0.557-1.130) | 0.200 | - | - |
| **T3-T4 vs T1-T2** | 370 | 2.598 (1.826-3.697) | <0.001 | 2.923 (1.885-4.531) | <0.001 |
| **N1 vs N0** | 258 | 2.029 (0.497-8.281) | 0.324 | - | - |
| **M1 vs M0** | 272 | 4.077 (1.281-12.973) | 0.017 | 3.386 (1.000-11.468) | 0.050 |
| **NAT9-high vs NAT9-low** | 373 | 1.916 (1.346-2.728) | <0.001 | 2.463 (1.550-3.916) | <0.001 |

Among the 45 patients with available follow-up data, 29 deaths occurred, and the median follow-up duration estimated using the reverse Kaplan–Meier method was 52.7 months. Kaplan–Meier analysis showed poorer overall survival in the NAT9-high group (Figure 2B). In Cox regression analyses, low NAT9 expression was associated with a lower mortality risk than high NAT9 expression in both the univariable model (HR = 0.266, 95% CI: 0.080–0.887, P = 0.031) and the multivariable model (HR = 0.279, 95% CI: 0.083–0.939, P = 0.039). Equivalently, the adjusted hazard ratio for high versus low NAT9 expression was 3.58 (95% CI: 1.06–12.05, P = 0.039). Because of the wide confidence interval and limited cohort size, this estimate should be interpreted cautiously (Table II).

**Table II.** Univariate and multivariable Cox regression analyses of overall survival in the clinical cohort.

| **Variable** | **N** | **Univariate HR (95% CI)** | **P value** | **Multivariable HR (95% CI)** | **P value** |
|---|---|---|---|---|---|
| **Age >60 vs <=60** | 45 | 1.756 (0.796-3.877) | 0.163 | - | - |
| **Male vs female** | 45 | 0.701 (0.313-1.568) | 0.387 | - | - |
| **T3-T4 vs T1-T2** | 45 | 2.729 (1.239-6.014) | 0.013 | 2.458 (1.110-5.439) | 0.027 |
| **N1 vs N0** | 45 | 2.261 (1.015-5.035) | 0.046 | 2.455 (1.068-5.646) | 0.034 |
| **M1 vs M0** | 45 | 2.899 (1.045-8.046) | 0.041 | 3.357 (1.138-9.898) | 0.028 |
| **G3-G4 vs G1-G2** | 45 | 1.364 (0.656-2.838) | 0.406 | - | - |
| **NAT9-high vs NAT9-low** | 45 | 3.76 (1.13-12.50) | 0.031 | 3.58 (1.06-12.05) | 0.039 |

Variables with P<0.05 in the univariate Cox regression analysis were included in the multivariable model. The multivariable model for the institutional cohort included T stage, N stage, M stage and NAT9 expression. A total of 29 deaths occurred among the 45 patients included in the survival analysis.

### NAT9 modulates malignant phenotypes of HCC cells in vitro

Given the link between NAT9 elevation and adverse survival outcomes in hepatocellular carcinoma patients, we next carried out a series of in vitro assays to evaluate the functional relevance of NAT9 to HCC cell growth, motility and invasion. NAT9 levels were first assessed across the liver cancer cell lines. Western blotting demonstrated higher NAT9 protein abundance in these liver cancer cell lines than in primary patient-derived hepatocytes (Figure 3A, B).

**Figure 3.**
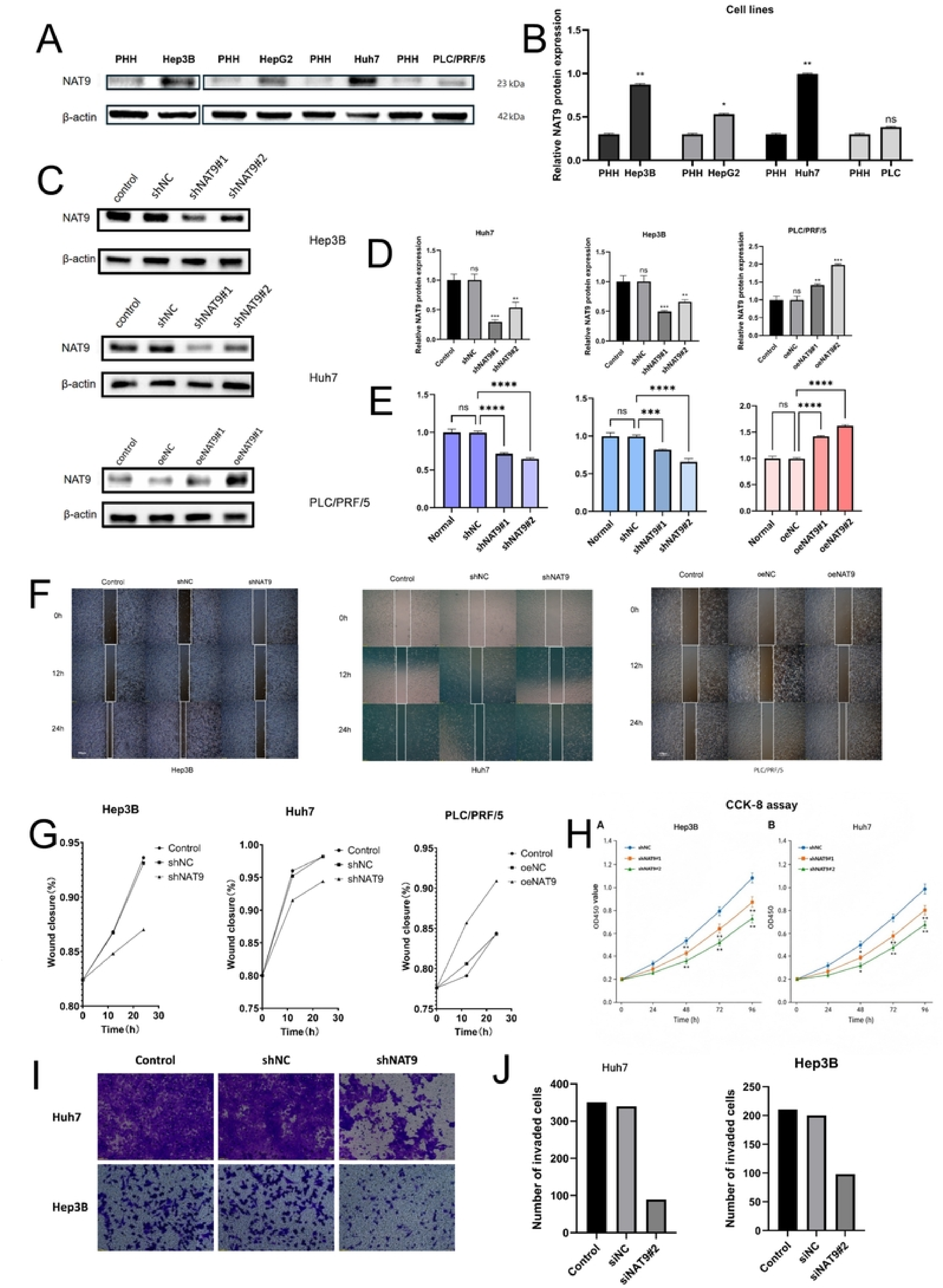
Functional effects of NAT9 modulation in HCC cells in vitro. (A, B) NAT9 expression in liver cancer cell lines. (C–E) Knockdown and overexpression efficiency of NAT9 in HCC cells. (F, G) Wound healing assays showing the effects of NAT9 knockdown or overexpression on cell migration. (H) CCK-8 assays showing the effect of NAT9 knockdown on HCC cell proliferation. (I, J) Transwell assays showing the effect of NAT9 knockdown on cell invasion. Quantitative data are presented as the mean ± standard deviation from three independent experiments (n = 3). Technical replicates or multiple microscopic fields within each independent experiment were averaged and were not treated as independent samples.

For subsequent functional validation, NAT9 expression was modulated in HCC cells by establishing stable NAT9 knockdown in Hep3B and Huh7 cells, as well as NAT9 overexpression in PLC/PRF/5 cells.

Changes in NAT9 expression after knockdown or overexpression were verified through mRNA-level detection and protein-level immunoblotting. The results showed that shNAT9 effectively reduced NAT9 expression in both Hep3B and Huh7 cells, whereas NAT9 overexpression markedly increased NAT9 expression in PLC/PRF/5 cells compared with their corresponding negative control groups (Figure 3C-E). Notably, the NAT9 immunoblot signal was substantially reduced following shNAT9 transduction, providing experimental support for the specificity of the NAT9 antibody used for Western blotting.

Wound-healing assays were used to evaluate HCC cell motility. NAT9-depleted cells displayed a markedly delayed wound closure rate relative to shNC cells, whereas NAT9-overexpressing cells showed accelerated wound closure compared with oeNC cells, indicating that NAT9 enhances the migratory potential of HCC cells (Figure 3F, G).

CCK-8 assays were subsequently conducted to determine whether NAT9 depletion affected HCC cell proliferation. Compared with the shNC groups, NAT9 knockdown markedly reduced the proliferative ability of HCC cells, indicating that NAT9 depletion suppresses the proliferative capacity of HCC cells (Figure 3H).

Consistent with the wound-healing results, Transwell assays confirmed that NAT9 silencing significantly reduced HCC cell motility and invasiveness relative to shNC controls (Figure 3I, J), providing further evidence that NAT9 depletion suppresses the migratory and invasive phenotypes of HCC cells.

Overall, NAT9 knockdown consistently suppressed HCC cell proliferation, migration and invasion, whereas NAT9 overexpression enhanced cell migration. These findings support a functional association between NAT9 expression and malignant phenotypes of HCC cells, although the effects of NAT9 overexpression on proliferation and invasion remain to be determined.

### Xenografts derived from shNAT9-Hep3B cells show reduced tumor growth in vivo

To obtain preliminary in vivo evidence regarding the association between NAT9 depletion and HCC tumor growth, stable shNC-Hep3B and shNAT9-Hep3B cells were used to generate subcutaneous xenografts.

Tumors formed by shNAT9-Hep3B cells expanded more slowly and maintained lower volumes than those in the shNC group during follow-up. At termination, the shNAT9 xenografts appeared smaller than the control xenografts (Figure 4A-C). These findings provide preliminary in vivo evidence that xenografts established from shNAT9-Hep3B cells exhibit reduced tumor growth compared with control xenografts, as reflected by lower tumor volume.

**Figure 4.**
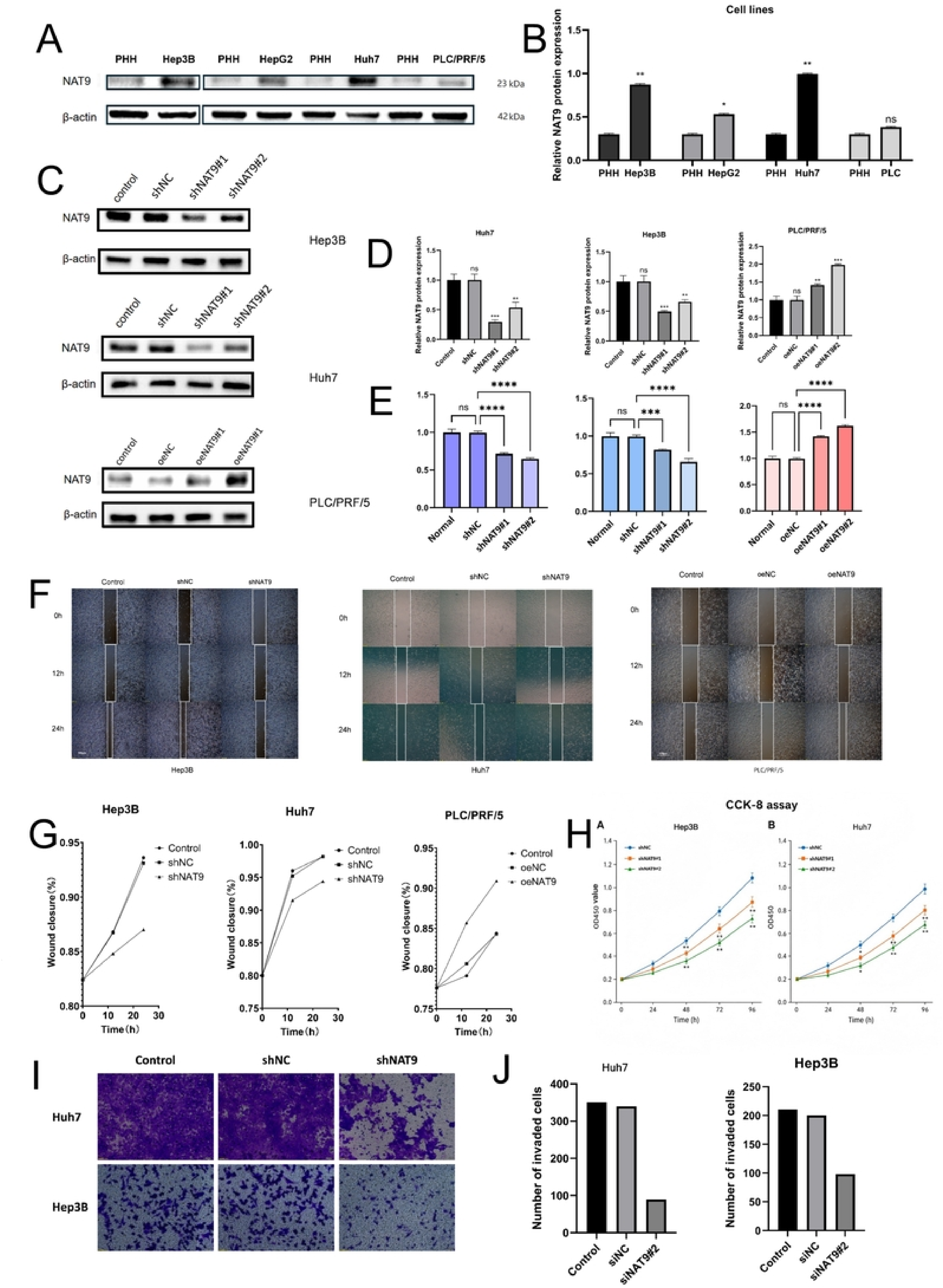
Reduced growth of xenografts derived from shNAT9-Hep3B cells in vivo. (A) Schematic workflow of the subcutaneous xenograft assay using stable shNC-Hep3B and shNAT9-Hep3B cells, with three mice in each group (n=3). (B) Representative images of subcutaneous xenograft tumors harvested from the shNC and shNAT9 groups. (C) Quantitative analysis of xenograft tumor volume during the observation period. Tumor volume was calculated using the formula V = 0.5 × a × b², where a represents the tumor length and b represents the tumor width. Data are presented as the mean ± standard deviation. *P < 0.05, **P < 0.01.

### NAT9 is associated with mTOR-related signaling pathways

Pathway enrichment analyses linked NAT9-associated genes to mTOR, PI3K-AKT-mTOR and focal adhesion pathways (Figure 5A, B). mTOR expression was higher in HCC tissues than in paired non-tumorous tissues (Figure 5C), and NAT9 expression correlated with several mTOR pathway-related genes in the TCGA-LIHC cohort (Figure 5D). STRING analysis further demonstrated connectivity among pathway-associated proteins, although this analysis does not establish a direct interaction between NAT9 and mTOR pathway components (Figure 5E). In HCC cells, NAT9 knockdown reduced the p-mTOR/mTOR and p-p70S6K/p70S6K ratios. Thus, NAT9 depletion was accompanied by reduced phosphorylation within the mTOR/p70S6K axis, supporting an association between NAT9 expression and mTOR-related signaling rather than a direct causal mechanism (Figure 5F, G).

**Figure 5.**
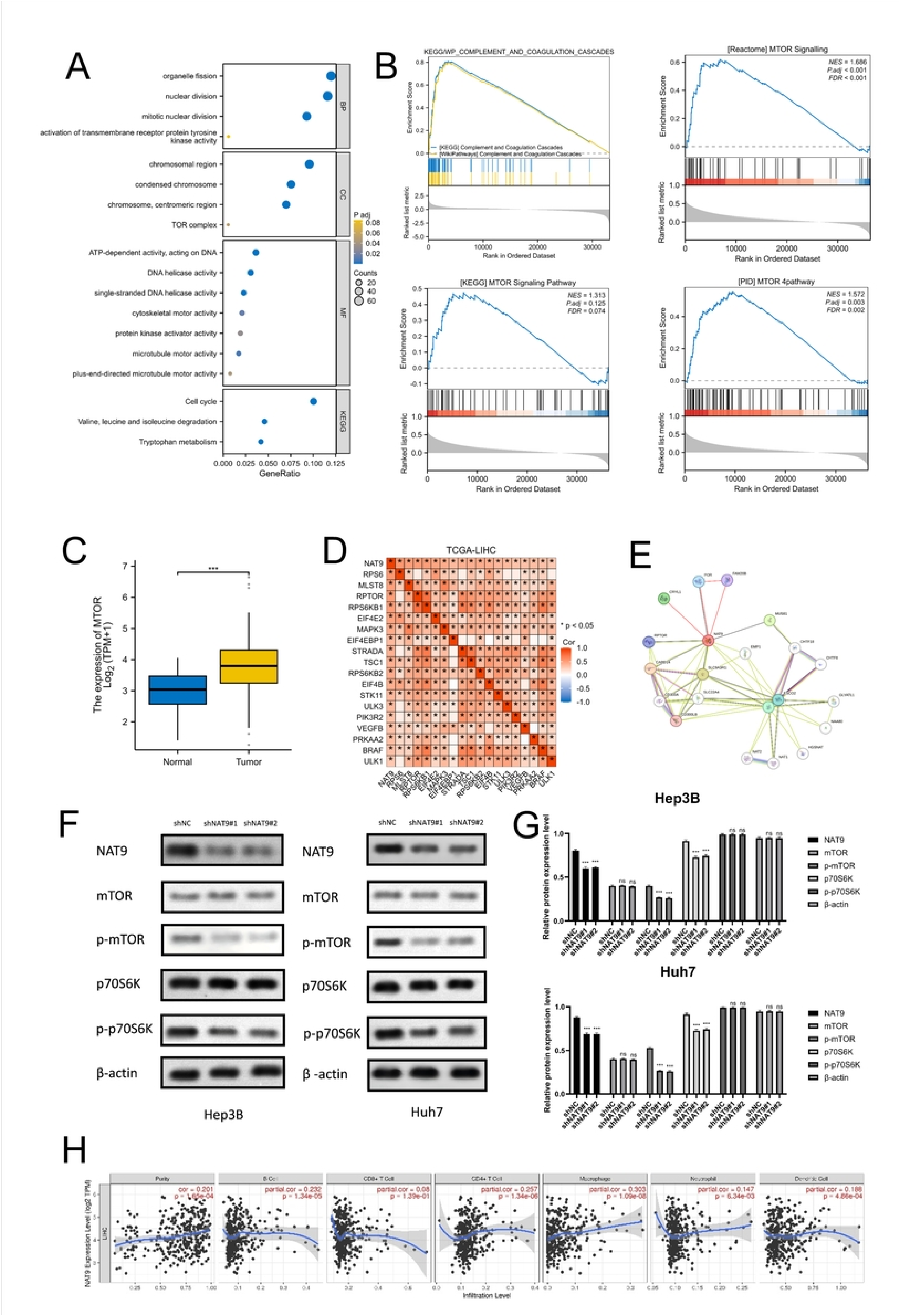
NAT9 is associated with mTOR-related signaling and immune-infiltration features. (A) GO, KEGG enrichment analysis of NAT9-related genes. (B) GSEA showing enrichment of NAT9-related pathways. (C) mTOR expression in liver cancer. (D) Correlations between NAT9 and mTOR pathway-related genes in the TCGA-LIHC cohort. (E) Protein interaction network. (F, G) Representative Western blotting images of NAT9, p-mTOR, total mTOR, p70S6K and p-p70S6K after NAT9 knockdown. (H) Correlations between NAT9 expression and TIMER-estimated immune-cell infiltration.

### NAT9 expression is associated with predicted immune infiltration and complement/coagulation-related pathway signatures

GSEA indicated that complement and coagulation cascades were preferentially enriched in NAT9-low samples, indicating an association between NAT9 expression level and these pathway signatures (Figure **5**B). TIMER analysis further indicated that higher NAT9 expression corresponded to lower predicted infiltration across multiple immune components, such as CD8+ T-cell populations, dendritic-cell subsets as well as neutrophils (Figure 5H). Collectively, these computational analyses reveal correlations between NAT9 expression, immune-cell infiltration estimates and immune-related pathway signatures in HCC. These findings are hypothesis-generating and do not establish a functional effect of NAT9 on the tumor immune microenvironment.

## Discussion

This study identifies NAT9 as a molecule with potential clinical and functional relevance in HCC. NAT9 expression was consistently elevated across public datasets, clinical specimens and liver cancer cell lines, and higher expression was associated with poorer overall survival. Functionally, NAT9 knockdown suppressed HCC cell proliferation, migration and invasion, whereas NAT9 overexpression enhanced cell migration. Xenografts derived from shNAT9-Hep3B cells also showed reduced growth compared with controls. Together, these findings support a role for NAT9 in HCC malignant phenotypes, particularly cell motility. However, the limited gain-of-function experiments, small xenograft cohort and absence of tumor-level confirmation mean that the functional and in vivo findings require further validation.

The biological importance of acetyltransferase-mediated regulation in cancer is increasingly recognized ^10,11^. N-terminal acetyltransferases modify a large proportion of human proteins and can influence protein stability, complex formation, subcellular localization and cellular behavior ^10,11^. Pan-cancer analyses have shown that altered expression of NAT genes is common across tumor types and may affect tumor dependency and patient prognosis ^12^. Specifically in HCC, NatB-mediated N-terminal acetylation has been reported to promote proliferative activity, cell-cycle progression as well as tumor formation^13^. In addition, elevated NAT10 expression has been reported as a marker of poor clinical outcome in HCC and has recently been implicated in HCC progression through acetylation-related regulatory mechanisms^14,15^. Our results add to this concept by pointing to NAT9 as a potential acetyltransferase-related molecule involved in HCC malignant progression. Although NAT9 has been annotated as a putative tubulin N-terminal methionine acetyltransferase, this predicted function has not been experimentally established as the mechanism underlying the phenotypes observed in our study. Moreover, Human Protein Atlas data indicate predominant nucleoplasmic localization of NAT9. Therefore, the tubulin-related annotation, subcellular localization and signaling associations identified here should be viewed as distinct observations rather than as a single established mechanistic pathway.

A key data-driven observation from our analysis was the association between NAT9 expression and mTOR-related signaling. PI3K-AKT-mTOR signaling plays a central role in HCC metabolism, proliferative capacity, survival, invasiveness as well as therapeutic resistance^19,21^. In our enrichment analyses, NAT9-related gene expression patterns were associated with mTOR, PI3K-AKT-mTOR and focal adhesion pathways. Importantly, these pathway associations emerged from the present data-driven analyses and should not be interpreted as a mechanistic extension of the predicted tubulin-related function of NAT9. In line with this observation, depletion of NAT9 decreased the phosphorylation ratios of mTOR and p70S6K, indicating that NAT9 depletion was accompanied by reduced activity of the mTOR/p70S6K signaling axis. Together, these observations support an association between NAT9 expression and mTOR-related signaling ^10,11,19^. Nevertheless, the present findings do not establish whether NAT9 directly regulates this pathway or whether the observed phosphorylation changes occur indirectly as a consequence of broader cellular alterations ^22^. Accordingly, the current evidence does not prove that NAT9 directly activates mTOR signaling. Rescue experiments using mTOR activators or inhibitors, together with broader assessment of upstream AKT and additional downstream effectors such as 4E-BP1, would be necessary to establish causal pathway dependence^19,21^. Accordingly, the predicted tubulin-related annotation of NAT9 and the mTOR-associated findings observed in this study should currently be interpreted as separate lines of evidence pending direct mechanistic investigation.

NAT9 expression was also associated with immune infiltration features. The HCC immune microenvironment is regulated by complex interactions among tumor cells, immune cell populations, stromal elements and inflammatory mediators^22,24–26^. Variations in the abundance and activity of cytotoxic lymphocytes, NK cells, antigen-presenting cell subsets, macrophages and granulocytic immune components are closely related to antitumor surveillance, immune escape, malignant progression and immunotherapeutic efficacy^22,24–26^. Complement signaling has complex and context-dependent roles in cancer, including effects on inflammation, immune-cell recruitment, immunosuppression and therapeutic response ^27,31^. Therefore, higher NAT9 expression may be associated with immune-infiltration patterns suggestive of a less immune-active tumor microenvironment in a subset of HCC. This possibility is intriguing but remains exploratory, because computational immune-infiltration estimation based on bulk transcriptomic data cannot fully resolve immune-cell functional states, spatial localization or direct cell-cell interactions^28,32^. This hypothesis should be further examined using spatial immunostaining, flow-based immune profiling or single-cell transcriptome sequencing.

The clinical implications of NAT9 are potentially relevant. Across public datasets as well as our local cohort, NAT9 abundance showed a stable link with survival outcome, supporting its possible role in prognostic assessment. Furthermore, because NAT9 is associated with HCC cell phenotypes and mTOR-related signaling, it may warrant further investigation as a candidate molecule of biological and potential therapeutic relevance^19,23^. Nevertheless, the study should be interpreted cautiously. The local survival cohort was small, and the multivariable estimate for NAT9 had a wide confidence interval, indicating limited precision. In addition, the mechanistic data were not yet supported by rescue experiments. These issues are particularly important for biomarker translation, because prognostic biomarker studies require adequate cohort size, transparent reporting, independent validation and careful evaluation of clinical utility^33,34^.

Several limitations should be acknowledged. First, this was a retrospective single-center study. The fresh-tissue analysis included only three paired HCC and adjacent liver specimens and should therefore be regarded as supportive validation, whereas the 57-patient FFPE cohort provides the principal institutional tissue-level evidence. Second, survival data were available for only 45 patients, with 29 deaths during follow-up. Although NAT9 remained associated with OS after multivariable adjustment, the wide confidence interval indicates limited precision, and the institutional survival analysis should be considered exploratory. In addition, different measurement platforms required different dichotomization strategies in the TCGA and local cohorts, and the robustness of these associations across alternative cutoffs requires further validation. Third, gain-of-function experiments were limited to cell migration, and the effects of NAT9 overexpression on proliferation and invasion remain unknown. The xenograft assay included only three mice per group, without tumor-level confirmation of NAT9 knockdown or assessment of proliferation markers such as Ki-67. Fourth, the predicted tubulin-related function of NAT9 was not directly investigated, and the observed association with mTOR signaling remains associative rather than causal; rescue experiments and broader pathway analyses will be required to establish pathway dependence. Fifth, two different NAT9 antibodies were used for Western blotting and immunohistochemistry. Although genetic knockdown supported the specificity of the immunoblot signal, additional orthogonal validation would strengthen confidence in NAT9 protein detection. Finally, the immune-infiltration and pathway-enrichment analyses were derived from computational analyses of public bulk transcriptomic data rather than experimentally profiled NAT9-manipulated cells. These findings should therefore be regarded as hypothesis-generating and require independent experimental validation.

Overall, NAT9 is consistently upregulated in HCC and is associated with unfavorable patient outcomes. Functional experiments support a role for NAT9 in malignant HCC cell phenotypes, while its relationships with mTOR-related signaling and immune-infiltration features remain associative. These findings identify NAT9 as a candidate molecule for further prognostic and mechanistic investigation in HCC.

## Ethics statement

This study involving human specimens was approved by the Ethics Committee of the First People’s Hospital of Lianyungang City (approval no. KY-20251118001-01). Written informed consent was obtained from all patients for the use of their clinical information and tissue specimens in this study. All animal experiments were approved by the Animal Ethical and Welfare Committee of KDC of NJMU (approval no. IACUC-26DS002) and were performed in accordance with institutional guidelines for animal care and use.

## Author contributions

Conceptualization: Chao Sun, Wei Hu, and Zengtao Bao. Methodology: Chao Sun, Chenglong Gao, and Fan Jiang. Software and bioinformatic analysis: Chao Sun. Investigation: Chao Sun, Chenglong Gao, Tong Cheng, Dali Wang, Haishen Yang, Fan Jiang, and Wei Hu. Resources: Tong Cheng, Dali Wang, Haishen Yang, Wei Hu, and Zengtao Bao. Data curation: Chao Sun and Chenglong Gao. Pathological evaluation: Tong Cheng and Wei Hu. Writing—original draft: Chao Sun. Writing—review and editing: Chenglong Gao, Fan Jiang, Wei Hu, and Zengtao Bao. Supervision: Wei Hu and Zengtao Bao. Funding acquisition: Wei Hu and Zengtao Bao. All authors read and approved the final manuscript.

## Acknowledgements

The authors would like to thank the Department of Pathology, the Department of Gastrointestinal Surgery and the Department of Hepatobiliary Surgery of The First People’s Hospital of Lianyungang for their support in this study.

## Availability of data and materials

The public datasets analyzed in this study are available from TCGA and GEO databases. The GEO datasets used in this study include GSE2127, GSE46408 and GSE57957. The clinical and experimental data generated during the current study are available from the corresponding authors upon reasonable request.

## Patient consent for publication

Not applicable. This manuscript does not contain any identifiable individual patient data, images or personal information.

